# Minimalistic transposon donor vectors enhance chimeric antigen receptor (CAR) T-cell engineering

**DOI:** 10.64898/2026.12.14.773948

**Authors:** Friederike Minutolo, Leon Gehrke, Corinne Marie, Csaba Miskey, Zoltán Ivics, Marco Schmeer, Ram Shankar, Martin Schleef, Hermann Einsele, Daniel Scherman, Razieh Monjezi, Michael Hudecek, Sabrina R. Friedel

## Abstract

The Sleeping Beauty (SB) transposon system enables virus-free and scalable engineering of chimeric antigen receptor (CAR) T-cells. In this process, the SB transposase stably integrates the CAR transposon DNA into the T-cell genome. To optimize transposition, we compared minicircle (MC), pFAR4 miniplasmid (MP), and conventional plasmid vector embodiments encoding the SB transposon and transposase, respectively, to generate CD19- and SLAMF7-CAR T-cells.

MC constituted the most efficient delivery system, combining the highest stable gene transfer rate with the lowest cellular toxicity, thereby facilitating the rapid generation of clinically relevant CAR T-cell yields. MP-mediated gene transfer was less efficient compared to MC as evaluated by CAR transposition rates and T-cell viability. However, both MC and MP were superior to conventional plasmid as transposon donor. Importantly, CAR T-cells generated by transposition from MC and MP retained robust antigen-specific antitumor activity in pre-clinical analyses.

In the absence of transposase, all vectors mediated transient transgene expression. However, MP- and MC-derived expression was more durable, consistent with sustained episomal persistence and alleviated DNA-associated cellular toxicity.

Further, minimal-sized vectors enabled efficient engineering of resting T-cells, with MC delivering the highest CAR transposition rates and CAR T-cell yield. Taken together, our findings highlight MC as the optimal SB transposon donor vector, that markedly outperforms conventional plasmid and alleviates manufacturing constraints by supporting rapid, scalable, and robust CAR T-cell production.

## Introduction

CAR T-cell therapy is a transformative treatment for selected hematologic malignancies. All approved CAR T-cell products are presently engineered using viral gene transfer [1], showing sustained CAR expression and acceptable genomic safety [2, 3].

Though viral gene delivery has proven potential in translational, early clinical, and commercial development of CAR T-cell therapies, the limited scaling and export of manufacturing, relatively slow turnaround, and challenges in determining sustainable pricing of CAR T-cell product pose significant constraints. There is hence a strong interest in validating alternative, virus-free gene delivery approaches in CAR T-cell engineering and production.

The *Sleeping Beauty (SB)* transposon system is a virus-free gene transfer technology that has been successfully used to manufacture CAR T-cells in clinical trials [4–7]. Similar to viral vectors, SB transposons integrate stably into the T-cell genome and permit sustained high-level expression of one or more genes of interest [8, 9]. The favorable genomic integration profile of SB transposons is well characterized, and the system offers high cargo capacity and scalability, while exhibiting only low immunogenicity [10–16]. The hyperactive SB100X transposase is being used in several pre-clinical and clinical projects with CAR T-cells due to the higher transposition rate that can be accomplished compared to less active SB transposase variants [17].

The two components, transposase and transposon, can be encoded either on the same or on distinct vectors. The transposon donor vector encodes the gene(s) of interest flanked by inverted terminal repeats (ITR). The transposase vector encodes a recombinase that binds to ITRs, catalyzing transposon mobilization from a donor vector and subsequent stable integration of the transgene through a cut-and-paste mechanism into TA dinucleotides of the host genome [11, 18–20]. Encoding the components on two distinct vectors, in particular using mRNA to encode the transposase, avoids re-transposition of the transgene leading to enhanced biosafety. It enables superior precision to control the kinetics of transposition and enables titration of high gene transfer efficiencies and vector copy number (VCN) [20].

We hypothesized that replacing conventional plasmid DNA as transposon donor with minimal-sized vectors has the potential to improve CAR gene transfer efficiencies and increase the yield of CAR-modified T-cells, owing to lower toxicity associated with DNA delivery into the cells and more efficient mobilization of the transposon from the donor vector. To test this hypothesis, we used either minicircles (MC) or miniplasmids (MP) that are Free of an Antibiotic Resistance gene (pFAR).

MPs and MCs are monomeric supercoiled DNA vectors. The MPs carry an amber suppressor tRNA and are propagated in an optimized *thyA* mutant *Escherichia coli* producer strain in the absence of thymidine [21]. Several types of mammalian cells have been genetically engineered with MP vectors including murine muscle, skin, liver, and human retinal/iris pigment epithelial cells [22, 23]. Two clinical lots of MP vectors encoding SB100X and pigment epithelium-derived factor (PEDF) have been produced for the treatment of patients suffering from age-related macular degeneration (AMD) and a third one, encoding two neurotrophic factors, entered a phase I/II clinical trial (ACTRN12618001556235) aiming at enhancing cochlear implant performance [22, 24–27] (CT-2018-CTN-01136-1).

MCs are small, circular, supercoiled, monomeric DNA sequences containing a eukaryotic expression cassette and are devoid of any bacterial backbone, such as a prokaryotic *origin of replication (ori)* and antibiotic resistance gene or other selective marker. They are generated through intramolecular recombination from a parental plasmid initially published in 1999 [28–30]. Since then, multiple studies published successful and efficient transfection of MC in several cell lines including stem-cell-derived neural stem cells [31], RDEB skin cells [32] and mesenchymal stem cells [33]. There are several ongoing phase I/IIa clinical trials using MC-based SB transposition in human T-cells to generate SLAMF7-CAR T-cells and ROR1-CAR T-cells for patients with hematologic and solid malignancies (e.g. CARAMBA-1: EU CT 2024-512643-23-00, LION-1: EU CT 2024-512019-36-00) [4, 14].

In the present study, we evaluated MC, MP and conventional plasmids in a head-to-head comparison as transposon donor vectors for SB-mediated CAR T-cell engineering. We determined stable gene transfer efficiencies and cellular toxicity of each vector in activated T-cells. We assessed transgene expression in the absence of transposase, and hence each vector’s transfection efficiency and episomal persistence in the cell. Finally, we investigated compatibility with messenger RNA (mRNA)-encoded SB100X and engineering of resting T-cells. We show that MCs are the superior embodiment for a transposon donor vector. MPs achieve lower gene transfer rates compared to MCs. Both minimal-sized vector embodiments are superior to conventional plasmids with improved T-cell viability and CAR T-cell yield.

## Material and methods

### Primary human T-cells

Peripheral blood was obtained from healthy donors following written informed consent for human subjects to participate in research protocols reviewed by the research ethics committee at the University of Würzburg, Germany.

### Tumor cell lines

CD19- and SLAMF7-negative K562 (ATCC: CCL-243), CD19 expressing tumor cell lines including K562/CD19, Raji (ATCC: CCL-86), JeKo-1 (ATCC: CRL-3006), and SLAMF7-expressing tumor cell lines including MM1S (CRL-2974), OPM-2 (ACC50) were cultured in RPMI-1640 supplemented with 10% fetal calf serum, glutamine, and 100 U/mL penicillin-streptomycin (all from Life Technologies, Darmstadt, Germany).

### Construction of transposon donor vectors

The CD19- and SLAMF7-CAR and the eGFP constructs used in this study were described before [34–39]. All the constructs are under the control of an EF1/HTLV hybrid promoter. In brief, the CD19-CAR construct comprises a single chain variable fragment (scFv) derived from α-CD19 monoclonal antibody (mAb) FMC63, an immunoglobulin G4 (IgG4)-Fc hinge spacer, CD3ζ, and a 4-1BB signalling domain *in cis* with a T2A element and a truncated human epidermal growth factor (EGFRt) serving as detection, selection, and depletion marker [40]. The SLAMF7-CAR construct comprises of a scFv derived from an α-SLAMF7 huLuc63 mAb linked to an IgG4-Fc hinge spacer, CD3ζ, and CD28 signalling domains co-expressed with EGFRt [41]. MCs encoding the eGFP, CD19-CAR, SLAMF7-CAR transposons, and SB100X transposase were generated from parental plasmids by PlasmidFactory (Bielefeld, Germany) via site-specific recombination published earlier [30]. pFAR4 miniplasmids (MP) carry identical eukaryotic expression cassettes and an amber suppressor tRNA sequence used as a selection marker for plasmid maintenance upon propagation in an optimized *Escherichia coli thyA* mutant (TM #47-9a) and using antibiotic and thymidine free media. The pFAR plasmids (MP) were purified using EndoFree plasmid preparation kits (Macherey-Nagel, Düren, Germany) [21].

The polyA-tailed, ARCA-capped SB100X mRNA was custom-produced by BioNtech SE (Idar-Oberstein, Germany).

### Generation of CAR T-cells

Peripheral blood mononuclear cells (PBMCs) were isolated from peripheral blood through centrifugation over Ficoll-Hypaque (Merck, Darmstadt, Germany). CD4^+^ and CD8^+^ T-cells were isolated from PBMCs by negative selection using magnetic-activated cell sorting (MACS) microbeads and magnetic cell separation protocol according to manufacturer’s instruction (Miltenyi, Bergisch-Gladbach, Germany). T-cells were activated by α-CD3/CD28 Dynabeads (Life Technologies, California, USA) at a T-cell to Dynabead ratio of 1:1 and cultured in T-cell medium, including 50 U/mL of recombinant human (rh) IL-2 (PROLEUKIN ® S, Novartis, Basel, Switzerland). On Day 2 post activation, 1×10^6^ activated T-cells were resuspended in 20 µL of P3 buffer (Lonza, Cologne, Germany) and electroporated using 16-well Nucleocuvette strips with 1 µg of each conventional plasmids encoding the CAR transgene flanked by the ITRs and SB100X transposase or equimolar amount of corresponding pFAR4 (MP) or MC vectors using the Lonza 4D-Nucleofector program for activated T-cells according to the manufacturer’s instructions (Lonza, Cologne, Germany). For electroporation with SB100X-encoding mRNA, an optimal CAR transposon to SB100X mRNA mass ratio of 1:4 was used [8].

T-cells were cultured in RPMI-1640 (Life Technologies, Darmstadt, Germany) supplemented with 10% human serum (Bayerisches Rotes Kreuz, Germany), glutamine (Life Technologies, Darmstadt, Germany), 100 U/mL penicillin–streptomycin (Life Technologies, Darmstadt, Germany), and 50 U/mL rhIL-2. T-cells were counted using Trypan blue (Life Technologies, Darmstadt, Germany) and Countess II FL (Life Technologies, California, USA).

### Immunophenotyping

The following conjugated mAbs were used for T-cell staining: CD4 (Miltenyi, Bergisch-Gladbach, Germany), CD8 (Miltenyi, Bergisch-Gladbach, Germany) (Clone SK1; Biolegend, California, USA), and 7-Aminoactinomycin to determine cell viability (7-AAD, Miltenyi, Bergisch-Gladbach, Germany). CAR^+^ T-cells were stained and detected with α-EGFRt antibody (ImClone Systems Inc.) conjugated to Alexa Fluor 647 in-house. EGFRt is a selection marker co-expressed with the CAR transgene. Immunophenotyping of T-cells was performed using BD FACSCanto II (BD, New Jersey, USA) and data were analysed by FlowJo software (Tree Star Inc.).

### *In vitro* analysis of CAR T-cell function

Prior to functional analysis *in vitro*, EGFRt^+^ T-cells were enriched by MACS selection via Miltenyi LS columns using biotin-conjugated α-EGFR mAb (ImClone Systems Inc.) and α-biotin MicroBeads (Miltenyi, Bergisch-Gladbach, Germany). After enrichment, CAR^+^ T-cells were expanded in an antigen-dependent manner with irradiated (80Gy) CD19^+^ or SLAMF7^+^ feeder cells at a T-cell to feeder cells ratio of 1:7 for 7 days. T-cells were cultured in T-cell medium as described before supplemented with 50 U/mL rhIL-2. The phenotype and EGFRt purity of the enriched and expanded T-cells were tested after 7 days. Functional assays of CAR T-cells were performed as follows. To assess the killing potency of CAR T-cells, the cells were co-cultured with 5×10^3^ target cells expressing firefly luciferase at defined effector-to-target cell ratios (E:T= 10:1, 5:1, 2.5:1, 1.25:1) for 24 h. After 3.5 h incubation, D-Luciferin firefly substrate (Biosynth, Staad, Switzerland) was added to the co-culture at the final concentration of 0.3 mg/mL and the luminescence signal was measured after 4 h and 24 h of co-culture with tumor cells using an Infinite 200 Pro luminometer (Tecan, Männedorf, Switzerland). Specific lysis was calculated using the standard formula and the killing potency of CAR T-cells were normalized to that of mock T-cells [42].

To evaluate cytokine secretion, 5×10^4^ target cells were co-cultured with effector cells at a E:T ratio of 2:1 (Raji, Jeko, MM1S) or 4:1 (K562 CD19, K562 CS1 and OPM-2). After 24 h, concentration of IL-2 and IFNγ in supernatant were quantified by ELISA kits (BioLegend, California, USA) following manufacturer’s instruction.

T-cell proliferation was assessed through CFSE dye dilution assay. 5×10^4^ CAR T-cells were labelled with 0.2µM carboxyfluorescein succinimidyl ester (CFSE, Thermo Fisher, Massachusetts, USA) and co-cultured with target cells at an E:T ratio of 4:1 in the absence of exogenous cytokines. After 72 h, T-cells were stained with α-CD3 mAb and 7-AAD to exclude dead cells from analysis and measured by a BD FACSCanto II (BD, New Jersey, USA). Data were analysed by FlowJo software (Tree Star Inc., Oregon, USA).

### Vector copy number analysis

Genomic DNA (gDNA) of CD19-CAR T-cells after EGFRt enrichment using MACS separation and expansion with feeder cells or after EGFRt enrichment using FACS and without expansion with feeder cells was isolated using PureLink Genomic DNA Mini kit (Invitrogen, California, USA). Prior to droplet digital PCR (ddPCR), to fragment the episomal vectors, 300 ng of gDNA were digested overnight at 37°C with 1µl of DpnI (20,000U/mL) (NEB, Frankfurt am Main, Germany), 3 µL of NEBuffer 3.1 and a final volume of 30 µL. Next, gDNA was fragmented with 1µL of CviQI (10,000U/mL) (NEB, Frankfurt am Main, Germany) at a final volume of 35 µL at 25°C for 2 h. ddPCR reaction contained ready-to-use ddPCR Supermix (Bio-Rad, Munich, Germany), 17 ng of each fragmented sample, 200 nM of TaqMan probe (FAM-agcagcatggtggcggcgct-BQH1), and 600 nM of each forward (5’-atctggatgtcggggatcag-3’) and reverse (5’-gcttgctcaactctacgtct-3’) in a final volume of 25 µL. The primers hybridize with the promoter sequence and the CAR coding sequence. Droplets were generated using QX100 device (Bio-Rad, Munich, Germany). The subsequent PCR amplification was performed in a thermal cycler using the following program: 95 °C 10 min; 40 cycles of 94 °C 30s, 55 °C 30s, 60 °C 45s; and final extension of 98 °C 10 min. Fluorescence measurements for each droplet were performed by a QX100 Droplet Reader (Bio-Rad, Munich, Germany). The results were analyzed using QuantaSoft software (Bio-Rad, Munich, Germany) and ribonuclease P/MRP 30 subunit (*RPP30*) gene as the copy number reference (two copies per genome).

### Statistical analysis

Data are presented as mean +SD. Statistical analyses were performed by Student’s t-test (two-sided paired or unpaired) using GraphPad, Version 7. Results with p<0.05 were considered significant.

## Results

### MC and MP transposon donor vectors confer superior CD19- and SLAMF7-CAR transposition compared with conventional plasmid

We generated plasmid, MP and MC transposon donor vectors to encode CD19- and SLAMF7-CAR transgenes. Both CAR transgenes contain a DNA sequence encoding a truncated Epidermal Growth Factor Receptor (EGFRt) as a transfection and selection marker. Restriction digestion confirmed total vector sizes of 6.6, 4.7, and 3.7 kilobase pairs (kbp) for the CD19-CAR-encoding plasmid, MP, and MC, respectively (Fig. 1A, B). By restriction digest, the CD19-CAR encoding region (2.5 kbp) was separated from the remaining vector sequences comprising the promoter, the ITRs and – in case of plasmid and MP – the vector backbone. Its cumulative size totaled up to approximately 4.1 kbp, 2.2 kbp and 1.4 kbp for the conventional plasmid, MP and MC vectors, respectively (Fig. 1A, B).

**Figure 1.**
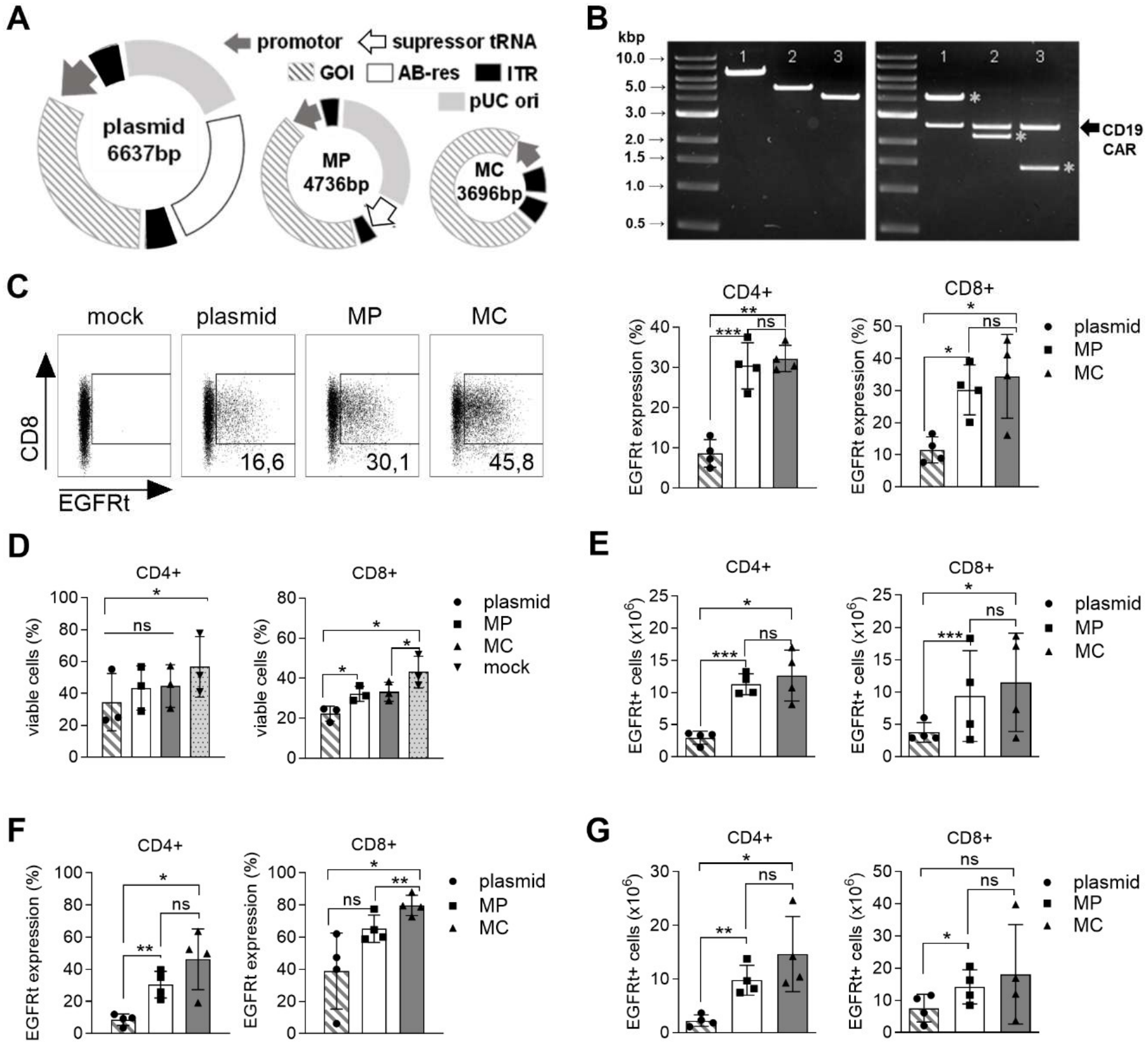
Efficiency of SB-mediated CAR transposition from conventional plasmid, MP or MC DNA vectors and related DNA-induced T-cell toxicity. **(A)** Schematic map of conventional plasmid, MP and MC CD19 CAR constructs, GOI: gene of interest, ITR: inverted terminal repeat, Ab-res: antibiotic resistant gene, ori: origin of replication, sup t-RNA: suppressor t-RNA (**B**) Restriction digestion analysis of plasmid, MP and MC encoding CD19-CAR. Left: single restriction digestions performed with Nhel. Right: double restriction digestion performed mith Nhel and NotI. Lanes: 1= plasmid, 2= MP and 3= MC, grey stars= promotor + ITRs + in case of plasmid and MP: bacterial backbone. 1 kb DNA ladder from NEB was used to compare the size of generated DNA fragments. (**C-G**) 10^6^ activated CD4^+^ and CD8^+^ T cells were electroporated with 1 µg of conventional plasmid encoding either CD19 (**C-E**)- or SLAMF7-CAR (F,G) or equimolar amounts of corresponding MP and MC DNA vectors. Cells were co-transfected with 1 µg of SB100x-expressing plasmid or equimolar amounts of MP or MC gene vectors. T cells electroporated without nucleic acids were used as mock control. (**C**) Efficiency of CD19-CAR transposition was assessed by measuring expression of EGFRt which is a detection marker co-expressed with the CAR transgene. A representative flow cytometric analysis of EGFRt expression in CD8^+^ CD19-CAR T cells on day 10 post electroporation (gated on living, i.e., 7-AAD negative cells) is shown. EGFRt expression was measured from 4 different donors in CD4^+^ (left graph) and CD8^+^ (right graph) T cells. **(D)** Percentage of living cells was determined by 7-AAD staining 24 h post electroporation from 3 different cell donors. **(E)** Yield of CD19-CAR^+^ T cells on day 10 post electroporation from 4 different donors Number of CAR^+^ T cells was calculated by multiplying the absolute number of living cells with the percentage of the EGFRt^+^ cell fraction. **(F)** Efficiency of SLAMF7-CAR transposition in CD4^+^ (left graph) and CD8^+^ (right graph) T cells by detecting the co-expressed tEGFR protein by flow cytometry (n=4 different cell donors) **(G)** Yield of SLAMF7-CAR^+^ T cells on day 10 post electroporation from 4 different donors. Number of CAR^+^ T cells was calculated by multiplying the absolute number of living cells with the percentage of the EGFRt^+^ cell fraction. Data shown are mean values + SD with p<0.05=*, p<0.005=**, p<0.0005=***, ns= not significant by Student’s t-test.

To evaluate vector-dependent transposition efficiency, we electroporated equimolar amounts of the corresponding transposase-transposon vector pairs (MC-MC, MP-MP, and plasmid-plasmid) into 1 × 10^6^ activated CD4^+^ or CD8^+^ T-cells. To facilitate an unbiased comparison of MC, MP, and plasmid as transposon donors, we encoded the hyperactive SB100X on a matched MC, MP and plasmid DNA vector to ensure robust, non-limiting transposase expression, rather than using mRNA, which mediates transient SB100X expression due to its shorter half-life [4].

First, we investigated the performance of the three vectors in CD19-CAR T-cell engineering by co-electroporating the respective CD19-CAR transposon donor and SB100X-encoding vector. Stable CAR expression was quantified 10 days after electroporation.

MC demonstrated the strongest performance, combining the highest stable gene transfer efficiency with the lowest rate of cellular toxicity. Compared to MP, MC conferred the highest CD19-CAR transposition rate in CD4^+^ T-cells (32.20% versus 30.43%; 1.1-fold) and CD8^+^ T-cells (34.45% versus 30.23%; 1.3-fold). The use of MC and MP as transposon donor resulted in high viability in CD4^+^ T-cells (44.6% versus 43.4%; 1.03-fold) and CD8^+^ T-cells (33.2% versus 32.2%; 1.03-fold). Collectively, the use of MC compared to MP resulted in higher absolute CAR^+^ T-cell yields in both CD4^+^ (12.6 × 10^6^ versus 11.3 × 10^6^; 1.1-fold) and CD8^+^ T-cells (11.5 × 10^6^ versus 9.36 × 10^6^; 1.23-fold; n = 4; Fig. 1C-E).

Both minimal-sized vectors were superior to conventional plasmid as the transposon donor. MP significantly increased CD19-CAR transposition in CD4^+^ T-cells from 8.65% to 30.43% (3.52-fold; p = 0.0004) and in CD8^+^ T-cells from 11.50% to 30.23% (2.36-fold; p = 0.0253; n = 4; Fig. 1C). At 24 h after electroporation, MP also increased T-cell viability 1.25-fold in CD4^+^ T-cells (43.4% versus 34.8%) and 1.45-fold in CD8^+^ T-cells (32.2% versus 22.2%; n = 3; Fig. 1D). The combined enhancement of transposition rate and increased viability yielded substantially higher absolute numbers of CAR^+^ T-cells following 10 days of *ex vivo* culture without antigen-dependent expansion. MP increased CD4^+^ CAR T-cell numbers from 2.9 × 10^6^ to 11.3 × 10^6^ cells (3.9-fold) and CD8^+^ CAR T-cell numbers from 3.9 × 10^6^ to 9.36 × 10^6^ cells (2.4-fold; n = 4; Fig. 1E). In prior work, we had demonstrated the superior CD19-CAR transposition efficacy, T-cell viability and CAR T-cell yield from MC transposon donor vectors compared to conventional plasmids [8].

Next, we investigated whether the vector-performance hierarchy – MC → MP → plasmid – was retained using an alternative CAR construct targeting SLAMF7. Relative to the conventional plasmid, MP and MC increased SLAMF7-CAR transposition 3.5- and 5.4-fold, respectively, in CD4^+^ T-cells (30.45% and 46.25% versus 8.62%; p = 0.0049) and 1.7- and 2.0-fold, respectively, in CD8^+^ T-cells (65.23% and 79.73% versus 38.91%; p = 0.1233; n = 4; Fig. 1F and Supplementary Fig. 1). MC mediated higher SLAMF7-CAR expression than MP in CD8^+^ T-cells (79.73% versus 65.23%; p = 0.0056), and in CD4^+^ T-cells (46.25% versus 30.45%, p= ns; n = 4; Fig. 1F).

Delivery of the SLAMF7-CAR transgene into CD4^+^ T-cells using MP and MC generated 9.8×10^6^ and 14.7×10^6^ CAR^+^ T-cells, respectively, representing a 4.3- and 6.4-fold increase in comparison to only 2.3×10^6^ CAR^+^ T-cells obtained with the conventional plasmid. The number of genetically CD8^+^ modified T-cells was 2- and 2.7-fold higher when using the MP and MC DNA vector, respectively (MP: 13.5×10^6^ and MC: 18.02×10^6^ vs. plasmid: 6.6×10^6^). MC rather than MP mediated transposition generated a 1.33-fold higher yield of CD4^+^ and CD8^+^ CAR T-cells (n=4; CD4^+^: p = 0.1, CD8^+^: p = ns; Fig. 1 G).

Overall, SLAMF7-CAR expression exceeded CD19-CAR expression across all evaluated conditions. In line with previous findings, this difference may reflect mutual stimulation and fratricide among SLAMF7-CAR T-cells, which can further increase the rate of CAR^+^ T-cells and yield of CAR^+^ T-cells [43].

Next, we investigated the durability of CAR expression, as stable transgene integration is typically required to support sustained antitumor activity. We enriched CD19- and SLAMF7-CAR T-cell products for EGFRt expression and subsequently expanded the selected cells using CD19^+^ or SLAMF7^+^ feeder cells, respectively. Both CAR T-cell products maintained stable transgene expression for nearly 2 months after electroporation, consistent with durable SB100X-mediated integration of the CAR transposon into the T-cell genome (Fig. 2 A-D).

**Figure 2.**
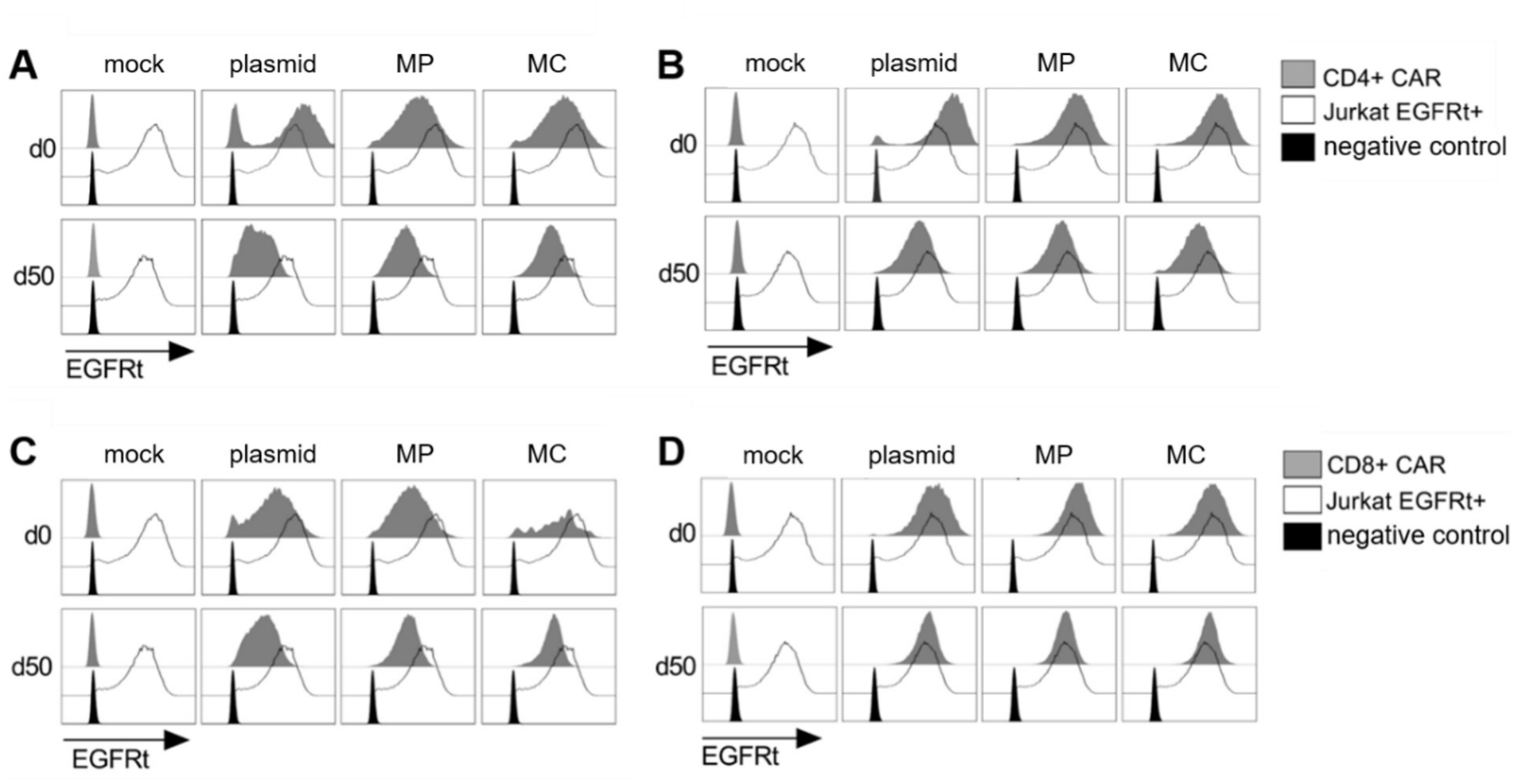
Stability of CD19- and SLAMF7-CAR T expression on CD4^+^ and CD8^+^ T cells engineered by SB transposition. (**A**, **B**) CD4^+^ and (**C**, **D**) CD8^+^ T cells were activated with α-CD3/CD28 Dynabeads and electroporated with 1 µg of each plasmid encoding CD19- (**A**, **C**) or SLAMF7-CAR (**B**, **D**) transposon and SB100X transposase or equimolar amounts of corresponding MP or MC vectors. EGFRt^+^ cells were enriched by magnetic-activated cell sorting and expanded with irradiated target-positive feeder cells. The EGFRt selection marker is encoded *in cis* with the CAR in SB transposon plasmid, MP and MC DNA vectors. CAR T cells were cultured in T-cell medium supplemented with rhIL-2 50 U/mL throughout the culture time. Histograms show EGFRt expression on day 0 and 50 post expansion. An EGFRt^+^ Jurkat cell line was used as a positive control for EGFRt expression level. Fluorescent minus one was used as the negative control.

Taken together, our findings highlight MC as the optimal SB transposon donor vector, combining the most effective CAR gene transfer with the lowest cellular toxicity and the highest absolute CAR T-cell yields. Both MC and MP markedly outperformed conventional plasmid as the transposon donor vector.

### High level CD19-CAR transposition from MP and MC with mRNA-encoded SB100X transposase

The delivery of mRNA-encoded SB100X transposase is a preferred embodiment in clinical research, because the short intracellular half-life of mRNA limits T-cell exposure to the transposase. To investigate CD19-CAR transposition efficiency, we nucleofected 1 × 10^6^ activated CD8^+^ T-cells with SB100X-encoding mRNA along with a CD19-CAR-encoding MC, MP or conventional plasmid transposon donor.

The co-delivery of CAR MC and SB100X mRNA resulted in the highest CAR transposition rates, consistent with the robust transposition profile observed for the MC/MC combination. MC/mRNA- and MP/mRNA-mediated CAR transposition exceeded transposition mediated by plasmid/mRNA by a factor of 3.6-fold or 3.2-fold (MC: 61.1%, MP: 53.4%, plasmid: 16.6%; means of plasmid/mRNA: n=2, MP/mRNA + MC/mRNA: n=3), respectively (Supplement Fig. 3).

Next, we investigated whether the vector-dependent differences in CAR transposition affected the function of the resulting CD19-CAR T-cells. We therefore performed functional assays using T-cells engineered with either plasmid, MP or MC donors in combination with SB100X mRNA, without prior EGFRt-mediated enrichment or antigen-dependent expansion (Supplementary Fig. 2). CAR T-cell products exhibited potent and specific cytolytic activity within 4 h and efficient proliferation of CAR^+^ T-cells in a 72-h CFSE dye-dilution assay (n=2, Supplementary Fig. 3 A, B).

Taken together, our findings highlight that transient SB100X mRNA delivery can be combined with MC or MP donor vectors to facilitate efficient and stable CAR integration while preserving robust T-cell cytolytic activity and proliferation. Moreover, these findings establish the MC/mRNA combination as the preferred delivery system, as it accomplishes the highest gene transfer with minimal cellular toxicity, in a manner that is suitable for clinical translation.

### MP and MC confer more durable episomal expression than conventional plasmid

Next, we investigated the mechanism underlying the enhanced CAR transposition from MC and MP by electroporating activated CD4^+^ and CD8^+^ T-cells with equimolar amounts of each enhanced green fluorescent protein (GFP)-encoding vector in the absence of SB100X.

During the first 3 days after electroporation, all vector embodiments (MC, MP and plasmid) mediated comparable GFP expression, reaching peak frequencies of 60% - 70% in CD4^+^ T-cells and 50% - 60% in CD8^+^ T-cells at 24 h, followed by a continuous decline in expression (n=4; Fig. 3 A, B).

**Figure 3.**
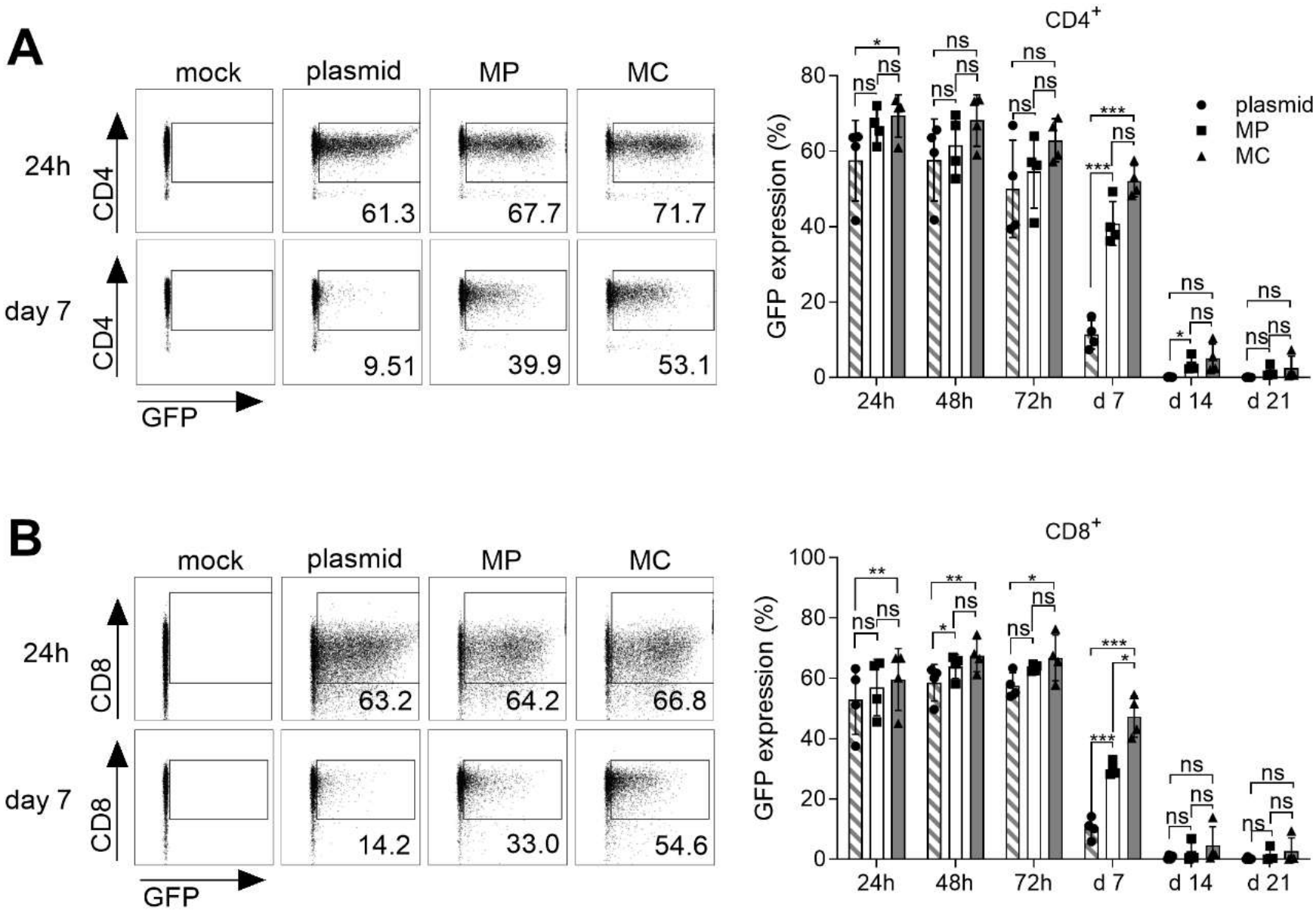
Transient expression of GFP after electroporation with conventional plasmid, MP or MC DNA vectors. **(A)** 10^6^ CD4^+^ and **(B)** CD8^+^ T cells were activated with α-CD3/CD28 Dynabeads and electroporated with a GFP-encoding transposon plasmid or equimolar amounts of MP or MC without SB100X transposase. Transient GFP expression was detected by flow cytometric analyses at 24 h, 48 h, 72 h and on day 7, 14 and 21 post electroporation. Left: representative dot plots after 24 h and 7 days post electroporation. Right graph: summary of GFP expression at indicated time points. Data shown are mean values + SD obtained from 4 different donors with p<0.05=*, p<0.005=**, p<0.0005=***, ns= not significant by Student’s t-test.

On day 7 post electroporation, GFP expression was markedly reduced in T-cells that were modified with the conventional plasmid compared with MP (CD4^+^ T-cells: 3.6-fold, p=0.0006; CD8^+^ T-cells: 3.0-fold, p=0.0003) and MC (CD4^+^ T-cells: 4.6-fold, p=0.0006; CD8^+^ T-cells: 4.6-fold, p=0.0009). MC conferred substantially higher episomal GFP expression than MP (CD4^+^ T-cells: 1.28-fold, p = 0.079, CD8^+^ T-cells: 1.58-fold, p= 0.01). By day 14 post electroporation, episomal GFP expression was no longer detectable from any vector condition.

Taken together, these findings indicate comparable delivery and transient gene expression from all three vector embodiments, but more durable episomal expression from MC and MP. This sustained episomal availability may facilitate more efficient transposon mobilization and, together with diminished cellular toxicity, may contribute to the superior stable gene transfer efficiencies achieved with minimal-sized vectors.

### CD19- and SLAMF7-CAR T-cells generated by SB transposition from MC and MP confer antitumor activity

We assessed the antitumor activity of the CAR T-cells generated through MC- and MP-mediated CAR transposition and compared their specificity and potency to CAR T-cells engineered with conventional plasmids.

Prior to functional assays, SLAMF7- and CD19-CAR T-cells were enriched for EGFRt expression and expanded with antigen-positive feeder cells (Fig. 4A and 4F, respectively).

**Figure 4.**
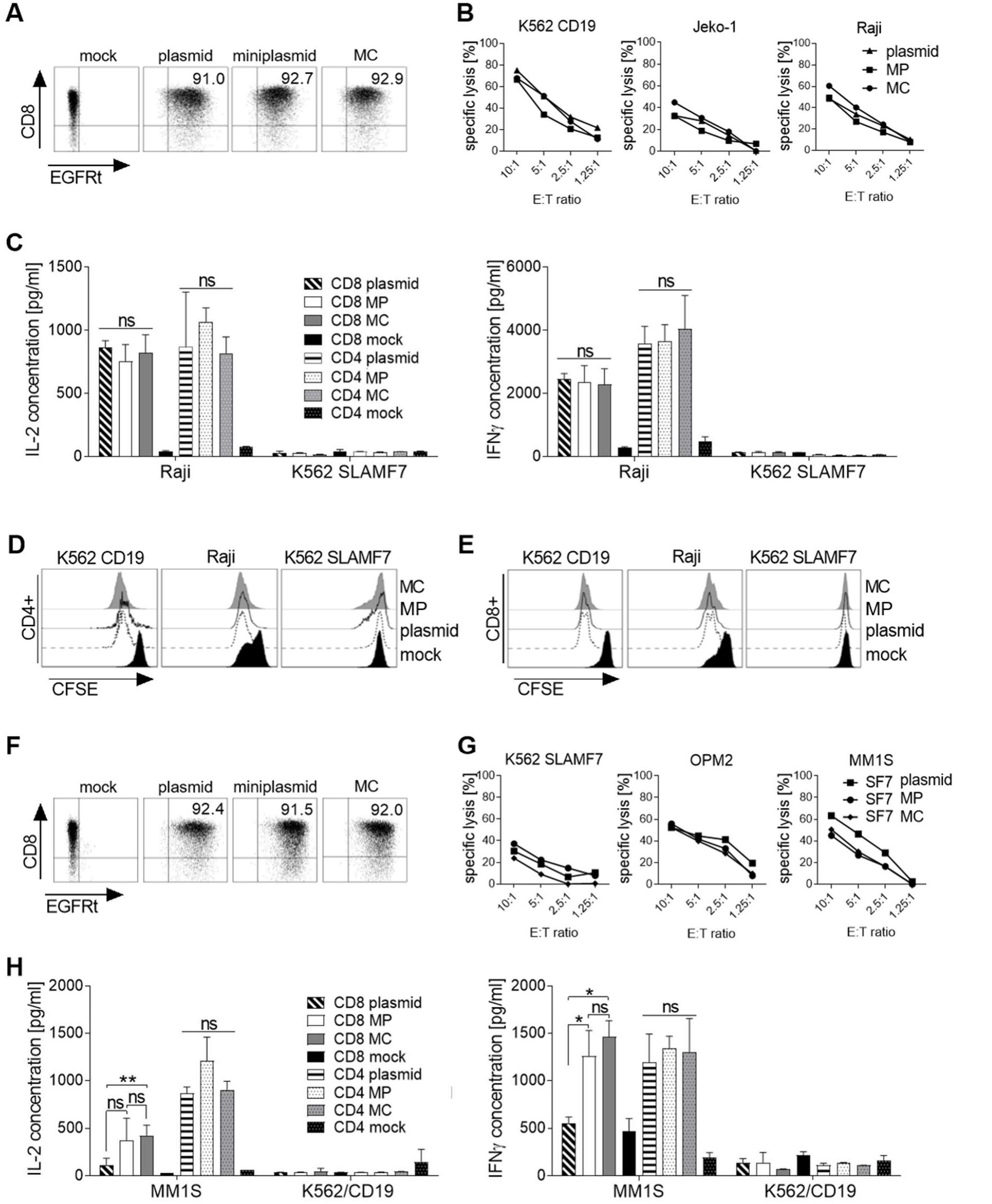
Antitumor potency of CD19- and SLAMF7-CAR T cells *in vitro*. **(A)** Phenotype of CD8^+^ CD19-CAR T cells after EGFRt enrichment and prior to functional assays. Representative flow cytometric dot plots show EGFRt expression after EGFRt enrichment by magnetic-activated cell sorting (MACS) and expansion with irradiated CD19^+^ feeder cells for 7 days. The EGFRt detection marker is encoded *in cis* with the CD19-CAR in SB transposon plasmid, mini and MC donor vectors. T cells electroporated without nucleic acids were used as mock. **(B)** Killing potency of CD8^+^ CD19-CAR T cells. CD8^+^ CAR T cells were co-cultured with target tumor cells stably expressing firefly luciferase and in the presence of luciferin at different effector to target (E:T) ratios. Specific cytotoxicity was evaluated after four hours of co-culture with a bioluminescence-based assay. Data shown are mean values obtained from two different donors. **(C)** Cytokine production of CD19-CAR T cells. CD8^+^ and CD4^+^ CD19-CAR T cells were co-cultured with target cells (Raji, K562/SLAMF7) for 24 h at the shown effector:target ratio and cytokine levels in the supernatant were measured by ELISA (assay performed in triplicates). Mean values + SD of IFN-γ and IL-2 produced by CAR T cells obtained from three different donors are shown with ns= not significant by Student’s t-test. **(D, E)** Proliferation of **(D)** CD4^+^ and **(E)** CD8^+^ CD19-CAR T cells generated by conventional plasmid-, MP- or MC-mediated SB transposition. CFSE-labelled CD19-CAR T cells were co-cultured with target tumor cell lines (K562/CD19, Raji, K562/SLAMF7) for 72 h at the shown effector:target ratio. No exogenous cytokine was added to the assay medium. A representative flow cytometric proliferation histogram is shown. **(F)** Phenotype of CD8^+^ SLAMF7-CAR T cells after EGFRt enrichment and prior to functional assays. Representative flow cytometric dot plots show EGFRt expression after EGFRt enrichment by MACS and expansion with irradiated SLAMF7^+^ feeder cells for 7 days. The EGFRt detection marker is encoded *in cis* with the SLAMF7-CAR in SB transposon plasmid, MP and MC donor vectors. **(G)** Killing potency of CD8^+^ SLAMF7-CAR T cells. CD8^+^ CAR T cells were co-cultured with target tumor cell lines stably expressing firefly luciferase and in the presence of luciferin at different effector to target (E:T) ratios. Specific cytotoxicity was evaluated after four hours of co-culture with a bioluminescence-based assay. Data shown are mean values obtained from 2 different donors. **(H)** Cytokine production of SLAMF7-CAR T cells. CD8^+^ and CD4^+^ SLAMF7-CAR T cells were co-cultured with target cells (K562/SLAMF7, MM1S, K562/CD19) at the shown effector : target ratio. After 24 h, the cytokine levels in the supernatant were measured by ELISA (assay performed in triplicates). Mean values + SD of IFN-γ and IL-2 produced by CD8^+^ and CD4^+^ T cells obtained from three different donors are shown with p<0.05=*, p<0.005=**, ns= not significant by Student’s t-test.

First, we evaluated antitumor function of CD19-CAR T-cells against CD19^+^ cell lines, K562/CD19, Raji and JeKo-1. All CD8^+^ CAR T-cells conferred similar potent cytolytic activity independently of the vector used for CAR transposition (n=2; Fig. 4B, Supplement Fig. 4A). Quantitative cytokine analysis after 24-h co-culture with a CD19^+^ target cell line revealed similar IL-2 and IFN-γ levels in the supernatant of CD8^+^ and CD4^+^ CD19-CAR T-cells (n=3; Fig. 4C). We then assessed the proliferation of the CAR T-cells in a 72-h co-culture assay by CFSE dye dilution. We observed best results when using MC to generate CD8^+^ or CD4^+^ CD19-CAR T-cells (n=2; Fig. 4D, E).

Further, we evaluated cytolytic activity of SLAMF7-CAR T-cells against the SLAMF7^+^ cell lines K562/SLAMF7, MM1S, and OPM-2. The SLAMF7-negative cell line K562/CD19 was used as a negative control. We observed comparable specific cytolytic activity in the CD8^+^ CAR T-cells generated through conventional plasmid-, MP- or MC-mediated transposition (n=2; Fig. 4G, Supplement Fig. 4B).

Quantitative cytokine analysis was performed on the supernatant of 24-h co-culture of CAR T-cells with SLAMF7^+^ tumor cells line. We detected comparable amounts of IL-2 in supernatant obtained from CD8^+^ SLAMF7-CAR T-cells that were generated using MP vectors or conventional plasmids. Significantly higher levels of IL-2 were detected in the supernatant of CAR T-cells that were engineered with MCs vs. conventional plasmids (co-culture with MM1S: p=0.01) (n=3; Fig. 4H). We also observed higher IFN-γ levels in supernatant of CD8^+^ SLAMF7-CAR T-cells that were generated using MP (co-culture with MM1S p=0.03) and MC (co-culture with MM1S: p=0.01) DNA vectors instead of conventional plasmids (n=3; Fig. 4H).

Taken together, our findings highlight that MC-mediated transposition generates CAR T-cells with robust and antigen-specific antitumor activity. CD19-CAR T-cells showed comparable cytolytic and cytokine responses across vector conditions, whereas SLAMF7-CAR T-cells derived from minimal-sized vectors displayed enhanced cytokine secretion relative to plasmid-derived CAR T-cells.

### Assessment of transposon vector copy numbers in CAR-expressing T-cells

We performed a precise TaqMan-based droplet digital PCR assay to quantify integrated CAR transposon copies in polyclonal CD4^+^ and CD8^+^ T-cells modified with either conventional plasmid, MP or MC vectors encoding the CD19-CAR transgene and SB100X.

First, we isolated genomic DNA of enriched and expanded CAR T-cells. Enrichment for CAR^+^ T-cells (by EGFRt selection) was performed either by magnetic-activated cell sorting (MACS) and antigen-dependent expansion or FACS-sorting.

In enriched and expanded CD4^+^ CD19-CAR T-cells, we measured an average of n=10.2 (range 7.5-12.8), n=8.6 (range 6.1-10.1), and n=10.4 (range 6.45-15.5) CAR copies for conventional plasmid, MP, and MC SB vectors, respectively (n=3, Fig. 5A). Corresponding VCNs in CD8^+^ CAR T-cells were 10.7 (range, 6.9–15.3), 11.7 (range, 10.4–12.4), and 10.9 (range, 7.6–14.9), respectively (n=3, Fig. 5A).

**Figure 5.**
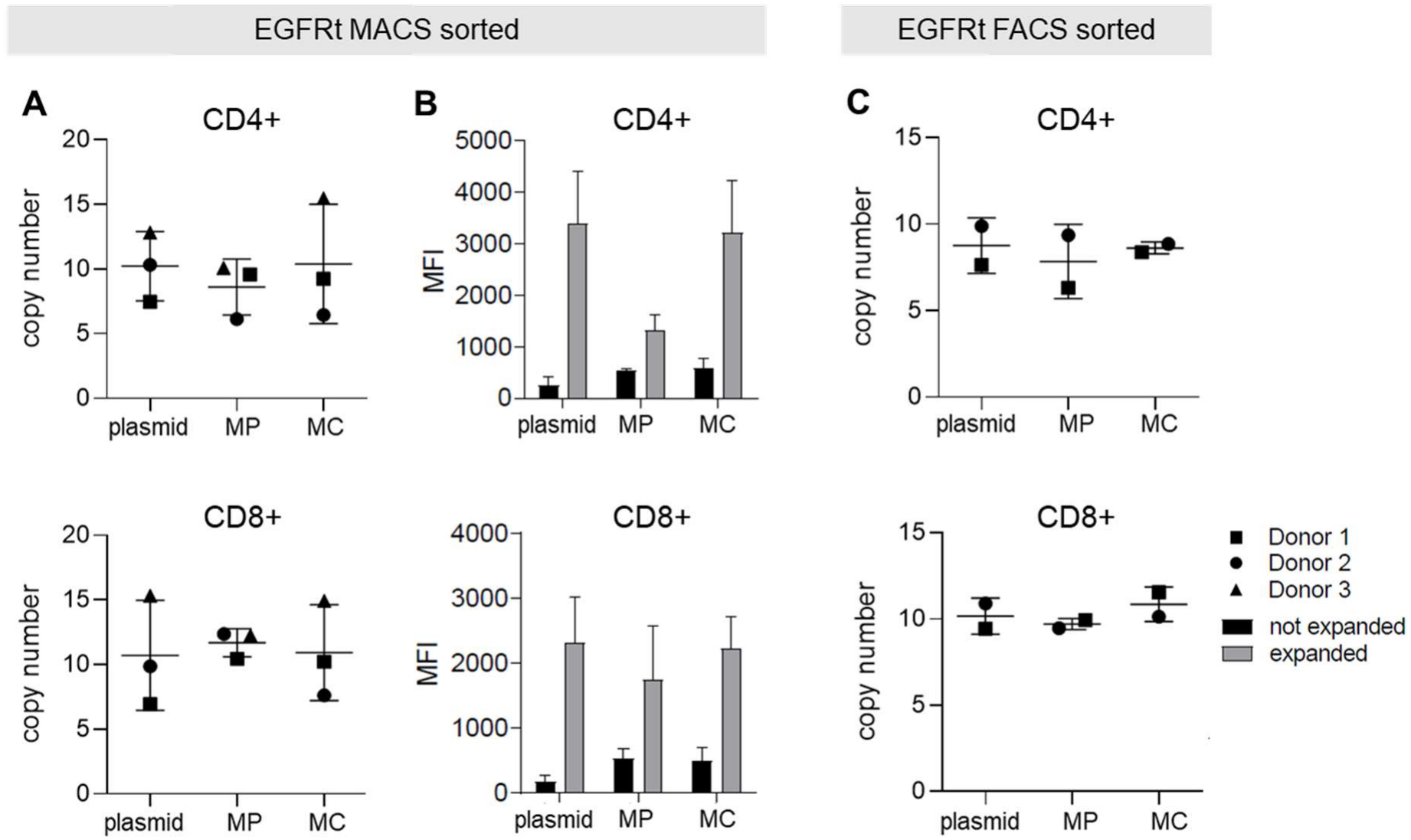
Assessment of CD19-CAR transposon copy numbers (A-C) CD4^+^ and CD8^+^ T cells were electroporated with equimolar amounts of CD19-CAR transposon donor vectors, plasmid, MP and MC, in combination with corresponding SB100X transposase-encoding DNA vector. **(A, C)** Copy number analyses were performed by digital droplet PCR (ddPCR) using specific primers anchoring in the promotor (reverse) and CAR region (forward). Inside each amplicon there is a fluorescent TaqMan probe for target detection in the Droplet Reader. (**A, B**) Prior to copy number analyses, T cells were enriched for EGFRt expression by magnetic-activated cell sorting (MACS) and expanded with CD19^+^ feeder cells for 7 days. **(C)** Prior to copy number analyses, T cells were enriched for EGFRt expression by flow cytometry cell sorting (FACS) on day 10 post electroporation. T cells were not expanded with feeder cells. **(B)** Mean fluorescent intensity (MFI) of EGFRt detection marker which is encoded in cis with the CAR transgene in SB transposon donor vectors was assessed by flow cytometric analysis using Flow Jo. Grey bars: MFI of EGFRt after EGFRt enrichment and subsequent expansion with CD19+ feeder cells. Black bars: MFI of EGFRt prior to EGFRt enrichment and expansion. Data presented are mean values ± SD obtained from three different donors.

Consistent with previous studies demonstrating a correlation between CAR VCN and EGFRt mean fluorescence intensity (MFI), serving as a surrogate for CAR expression, we hypothesized that EGFRt enrichment and antigen-dependent expansion may preferentially select CAR^high^ - expressing T-cells, thereby increasing the measured VCN [8].

We therefore compared EGFRt MFI before and after enrichment of CD19-CAR T-cells. Notably, enrichment increased EGFRt MFI by 13.3-, 2.4-, and 5.5-fold in CD4^+^ CAR T-cells and by 10.5-, 3.2-, and 4.5-fold in CD8^+^ CAR T-cells engineered using conventional plasmid, MP, and MC, respectively (n = 3; Fig. 5 B).

We also determined the CAR VCN in T-cells that we enriched through FACS by EGFRt expression, without subsequent antigen-dependent expansion. In CD4^+^ CD19-CAR T-cells, we measured an average of n=8.7 (range 7.7-9.9), n=7.8 (range 6.1-9.6), and n=8.5 (range 8.3-8.8) CAR copies for conventional plasmid, MP, and MC SB vectors, respectively (n=2, Fig. 5C). In CD8^+^ CD19-CAR T-cells, we obtained an average of n=10.2 (range 9.3-11), n=9.6 (range 9.3-9.9) and n=10.7 (range 10-11.4) CAR copies when conventional plasmid, MP, and MC SB vectors were used, respectively (n=2, Fig. 5C).

Taken together, these findings suggest that the analyzed SB vector embodiments generate broadly comparable CAR VCNs, whereas EGFRt enrichment and antigen-dependent expansion may preferentially enrich CAR^high^-expressing T-cells, that may harbour a higher VCN.

### MC transposon donor vectors confer efficient CAR gene transfer in resting T-cells

Next, we hypothesized that the enhanced CAR transposition of MP and MC would facilitate SB-mediated CAR transposition in resting T-cells. We therefore compared CD19- and SLAMF7-CAR transposition from conventional plasmid, MP and MC without prior anti-CD3/CD28 activation.

We assessed CAR expression level and yield of CAR^+^ T-cells on day 10 post electroporation. Without activation, the SB CAR transposition rate was markedly decreased independent from the transposon donor vector (Fig. 6). Compared to conventional plasmids, CD19-CAR transposition from minimal-sized vectors resulted in higher CAR transposition in resting CD4^+^ (conventional plasmid = 5.87%, MP = 10.19%, MC = 13.6%) and CD8^+^ (plasmid = 9.4%, MP = 17.2%, MC = 19.2%) T-cells (Fig. 6A, B).

**Figure 6.**
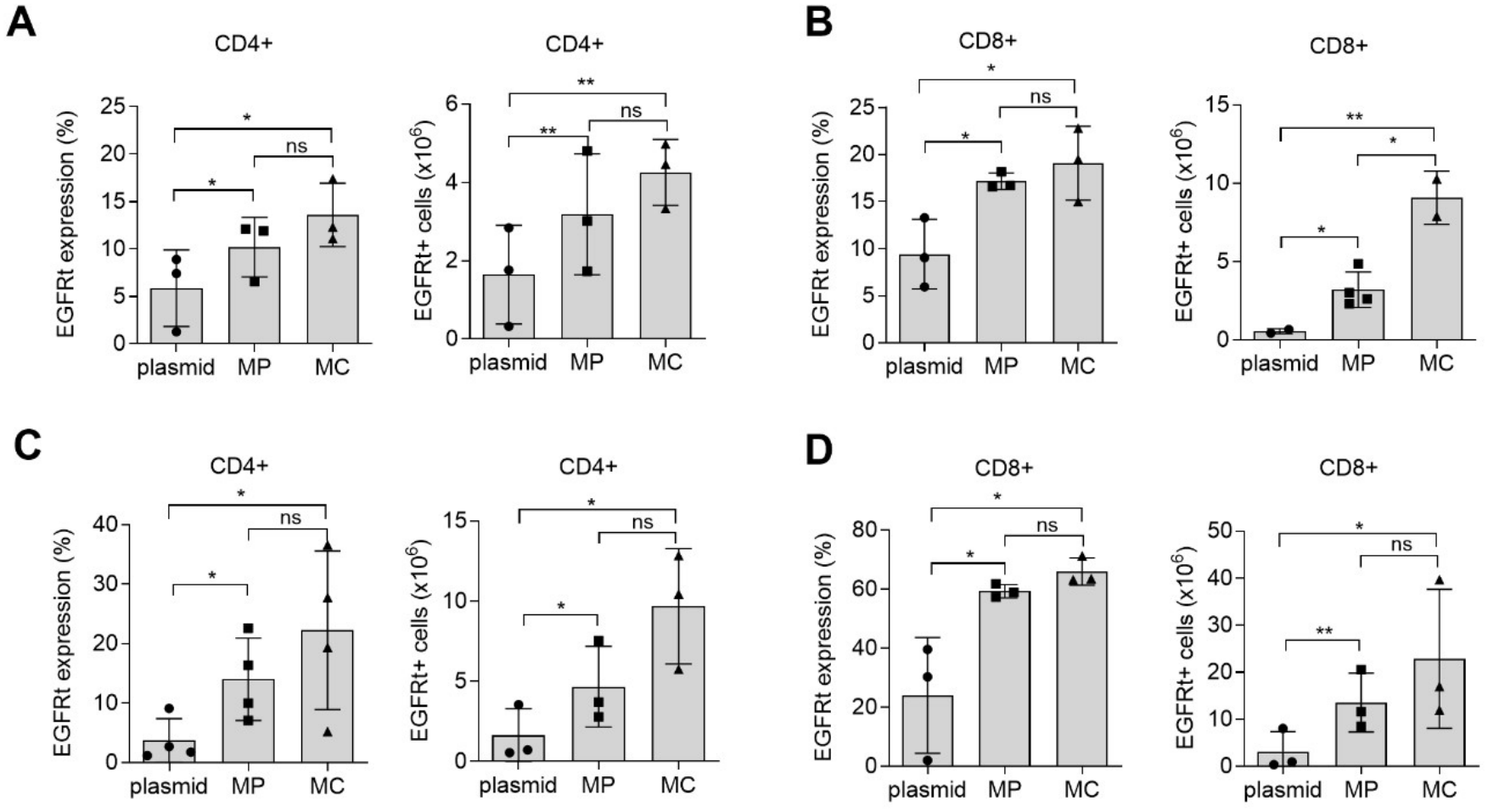
CD19- and SLAMF7-CAR transposition in resting T cells. Without prior activation with α-CD3/CD28 Dynabeads, (**A**, **C**) CD4^+^ and (**B**, **D**) CD8^+^ T cells were electroporated with 1 µg of each conventional plasmid encoding the SB100X transposase and (**A**, **B**) CD19- or (**C**, **D**) SLAMF7-CAR transgenes or equimolar amounts of corresponding MP or MC vectors. (**A-D**) Left graphs display percentage of EGFRt expression and right graphs show yields of CAR T cells generated 10 days post electroporation from an input of 10^6^ cells. Number of CAR^+^ T cells was calculated by multiplying the absolute number of living cells with the percentage of the EGFRt^+^ cell fraction. Data shown are mean values + SD with p<0.05=*, p<0.005= **, ns= not significant by Student’s t-test. Three different donor cells were used to generate CD19-CAR T cells and four to produce SLAMF7-CAR T cells.

We achieved significantly higher numbers of CAR^+^ T-cells in resting CD4^+^ (conventional plasmid = 1.6×10^6^, MP = 3.2 ×10^6^, MC = 4.3 ×10^6^) and CD8^+^ (conventional plasmid = 0.6×10^6^, MP = 3.5×10^6^, MC = 9×10^6^) T-cells when transposition was mediated by minimal-sized vectors rather than conventional plasmids (Fig. 6A; B).

SLAMF7-CAR transposition from MC and MP in resting T-cells outperformed conventional plasmid in CD4^+^ (conventional plasmid = 5.87%, MP = 10,1%, MC = 13.6%) and CD8^+^ (conventional plasmid = 24%, MP = 59.3%, MC = 66%) T-cells (Fig. 5C, D). This resulted in substantially higher number of SLAMF7-CAR^+^ T-cells in resting CD4^+^ (conventional plasmid = 1.6×10^6^, MP = 4.7×10^6^, MC = 9.7×10^6^) and CD8^+^ (conventional plasmid = 3.1×10^6^, MP = 13.5×10^6^, MC = 22.9×10^6^) T-cells when transposition was mediated by minimal-sized vectors (Fig. 6C, D).

Our findings show the feasibility of robust and stable gene transfer into resting T-cells using MC and MP, enabling a short manufacturing process while preserving a less differentiated T-cell phenotype and enhanced T-cell fitness. Importantly, this approach may facilitate bedside CAR T-cell manufacturing and, potentially, in vivo gene transfer. Consistent with the data obtained with activated T-cells, MCs constituted the optimal delivery system, producing the highest CAR transposition rates and absolute numbers of CAR^+^ T-cells.

## Discussion

Over the course of the last decade, several CAR T-cell products based on viral gene transfer received approval for the treatment of various hematologic, B-cell lineage malignancies [43–45]. However, scalable, rapid, and cost-effective manufacturing remains a major determinant and restriction for patient access in a global perspective. Large-scale viral vector manufacturing remains complex and costly, thereby hampering the global accessibility of CAR T-cell and other cell-based therapies. The challenges include consistent quality controls to prevent contamination with replication-competent viruses, and ensuring batch-to-batch consistency. In addition, the logistics and handling of viral vectors require highly specialized infrastructure [46–48].

The nonviral gene transfer mediated by the *Sleeping Beauty* (SB) transposon system provides an efficient and accessible strategy for stable gene expression, while it shows a beneficial genomic insertion profile [12–14, 17, 22, 49]. Clinical trials have established the feasibility of SB-mediated CAR T-cell engineering [4,6,51]; however, when using conventional plasmids transposition efficiency and plasmid-associated cellular toxicity remain major constraints [4, 6, 50]. Since its discovery, the SB system has been refined in order to improve its gene transfer efficiency [6, 13, 51]. In this study, we performed a head-to-head comparison of conventional plasmid, minimal-sized miniplasmid (MP), and bacterial backbone-free minicircle (MC) vectors for efficient and safe CAR T-cell production. Importantly, MP and MC mediated superior stable CAR expression, increased CAR T-cell yields, and diminished cellular toxicity compared with conventional plasmids. MC further enhanced transposition efficiency and CAR T-cell yield relative to MP without increasing genomic transposon copy numbers. Notably, both minimal-sized vectors facilitated superior CAR gene transfer in resting T-cells, potentially shortening manufacturing time while preserving less-differentiated naïve-like and central memory T-cell phenotypes associated with enhanced antitumor potency [52–57].

The superior performance of minimal-sized vectors may reflect favourable proximity of the left and right inverted terminal repeats (ITRs), promoting more efficient paired-end complex formation and transposition [19, 58, 59]. In addition, depletion of bacterial backbone sequences and unmethylated cytosine-phosphate-guanine (CpG) motifs may diminish dose-dependent type I interferon responses, associated cellular toxicity and elimination of the vector within the host cell [51, 60, 61]. Consistent with these observations, our data strongly suggest that the use of minimal-size DNA vectors lacking all (MC) or part (MP) of the bacterial backbone simultaneously increases T-cell viability and vector stability within cells [23]. By enhancing CAR expression and preserving T-cell viability, minimal-sized donor vectors facilitate the rapid generation of therapeutically relevant CAR T-cell doses, thereby shortening *ex vivo* culture and obviating repetitive, prolonged antigen-dependent expansion [39]. Further, minimal-sized vectors lack an antibiotic resistance gene which mitigates the potential risk of horizontal transfer to host bacteria and integration into host genome [8, 10].

Notably, substituting SB100X-encoding DNA vectors with transient SB100X mRNA resulted in a similar transposition efficiency and antitumor potency of the resulting CAR T-cells. Use of SB100X in an mRNA format most likely prevents the genotoxicities related to local and distance hopping of integrated CAR transposons and undesirable integration of transposase cargo into the T-cell genome [62]. Achieving comparable transposition rate with SB100X-encoding plasmid and mRNA supports the notion that the majority of transposition activity occurs early after electroporation, and that longer exposure to transposase might not increase transposition rate.

One safety feature associated with clinical application of integrative vectors, including viral and transposon vectors, is their transgene integration number and sites. Recently, the FDA reported several cases of T-cell malignancies in patients post CAR T-cell treatment including CAR^+^ T-cell lymphoma. The reported risk is associated with all current approved anti-BCMA and anti-CD19 CAR T-cell products, which are engineered by lentiviral or retroviral transduction. Patients receiving CAR T-cell therapy usually are immuno-compromised and often underwent multiple treatments including chemotherapy, radiotherapy or allogeneic/autologous stem cell transplantation. These patients already own an augmented risk of genetic alterations leading to secondary malignancies which complicates the separation of causal mechanisms [63]. Further investigations are ongoing to understand the mechanisms and origin of secondary malignancies (FDA Report 2023 [64]). In the CARTELL study, 2 of 10 patients infused with CD19-CAR T-cell products engineered using *piggyBac* transposon system developed CAR T-cell derived lymphoma [65]. The investigation revealed that the malignant transformation was potentially due to multiple genetic alternations including gene copy number variations that was not correlated to the *piggyBac* transposon copy number or insertion site [66].

Previous studies have demonstrated a close-to-random integration site pattern for SB transposons with a considerably lower predilection for highly active genes, oncogenes, and transcriptional regulatory units in comparison to viral vectors and other transposon systems i.e., *piggyBac* and Tol2 [23, 67]. A similar integration site profile was observed when MP was used as the SB transposon donor vector for the engineering of retinal pigment epithelial cells [23] and in our prior study on SB integration site profiles in CAR T-cells that were modified with MCs [8].

It is anticipated that the safety profile of engineered cell products will be further improved with the next generation of nonviral strategies for targeted transgene insertion via the SB system, and CRISPR/Cas9. The efficiency of site-specific insertion with most of the current approaches, however, is still substantially lower than what we have achieved here [1, 68, 69].

Taken together, our findings highlight MC as the superior SB transposon donor vector for CAR T-cell engineering. By combining stable gene transfer efficiency, diminished cellular toxicity, durable transgene expression, and compatibility with resting-cell engineering and transient transposase delivery, MCs facilitate rapid, scalable, and affordable CAR T-cell manufacturing. Importantly, the feasibility of effective and stable MC-mediated gene transfer into resting T-cells will enable very short manufacturing processes, including bedside CAR T-cell production and, perspectively, *in vivo* gene transfer.

## Acknowledgments and funding

The authors acknowledge funding that supported the project from the “Center for Personalized Molecular Immunotherapy” funded within the EFRE-program of the European Union (Europäischer Fond für regionale Entwicklung); by the German Ministry for Research, Technology and Space (BMFTR, Bundesministerium für Forschung, Technologie und Raumfahrt, grant #13N15986), by the German Research Foundation (Deutsche Forschungsgemeinschaft, DFG, SFB-TRR 338/2 2021-452881907, SFB-TRR 221/3 2018-324392634), by CAR FACTORY (grant no. 70115200), by German Cancer Aid (Stiftung Deutsche Krebshilfe) and Stiftung Forschung hilft. The authors are members of the National Center for Tumor Diseases (NCT) WERA. SF received funding from the DKMS John Hansen Research Grant. The authors are supported by the European Union’s innovation program under grant agreements No 101016909 (AIDPATH to MH & HE), No 754658 (CARAMBA to MH, HE & SF), and the Innovative Medicines Initiative 2 Joint Undertaking under grant agreement No 853988 (imSAVAR to MH & HE) and No 945393 (T2EVOLVE to MH & HE). This Joint Undertaking receives support from the European Union’s Horizon 2020 research and innovation program and EFPIA. MH and SF are members of the SaxoCell consortium (03ZU2111CE).

## Author contributions

F.M. and L.G. designed and conducted experiments and curated the data. F.M., S.F., R.M., M.H. analyzed data, wrote and edited the manuscript. R.M., S.F., M.H., Z.I. and C.M. designed and supervised experiments and lab work. M.H. and H.E. provided conceptual advice to the project. C.M. and D.S. designed and manufactured the pFAR vectors. M.Schm., R.S. and M. Schl. designed and manufactured the MC vectors. All authors discussed the results, reviewed and approved the manuscript.

## Ethical Approval

PBMC were isolated from leukocyte reduction chambers, a byproduct of platelet apheresis [70]. After written informed consent to participate in research protocols, it was approved by the Institutional Review Board of the University of Würzburg.

## Competing interests

M.H. and Z.I. are listed as co-inventors on a patent application and, in some jurisdictions, granted patent on the use of minicircle vectors for gene-transfer in lymphocytes that has been licensed to industry. Z.I. is listed as a co-inventor on patent applications and, in some jurisdictions, granted patents on SB transposases and transposons that have been licensed – in part – to industry. M.H. is listed as a co-inventor on patent applications and granted patents that have been filed by the Fred Hutchinson Cancer Research Center, Seattle, WA and the University of Würzburg, that are related to CAR technologies and that have been licensed – in part – to industry. M.H. is a co-founder and equity owner of T-CURX GmbH, Würzburg, Germany. S.R.F. is listed as co-inventor on granted patents and patent applications related to CAR technologies and holds a secondary employment at T-CURX GmbH, Würzburg, Germany. M.Schm. and M.Schl. are listed as co-inventors on patent applications relating to the minicircle technology, M.Schm., R.S. and M.Schl. are employees of PlasmidFactory GmbH. D.S. and C.M. are co-inventors on a patent related to the miniplasmid technology.

