## Supplemental figures for "Minimalistic transposon donor vectors enhance chimeric antigen receptor (CAR) T-cell engineering"

### Supplement

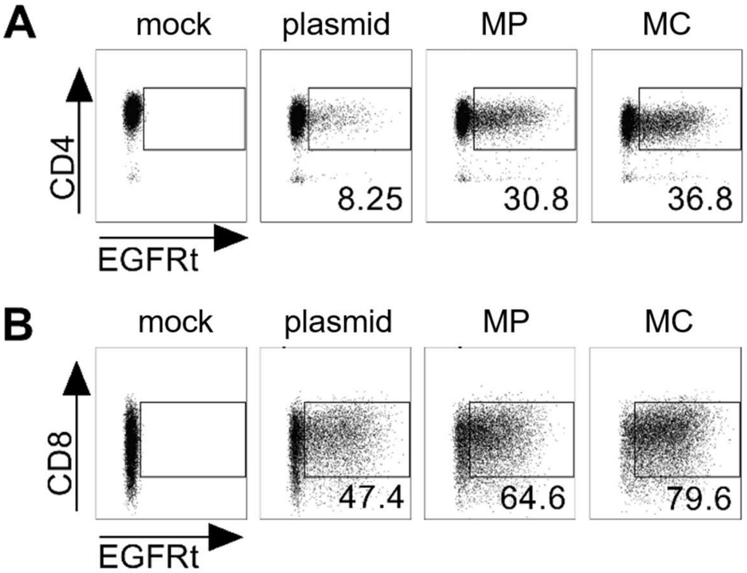


**Supplement Fig. 1. SLAMF7-CAR expression efficiency after SB-mediated CAR transposition from conventional plasmid, MP and MC DNA vectors**

$10^6$Activated **(A)** $CD4^+$ and **(B)** $CD8^+$ T cells were electroporated with 1 µg of each conventional plasmid encoding SLAMF7-CAR and SB100X or equimolar amounts of corresponding MP and MC DNA vectors. Representative flow cytometric analysis of EGFRt expression which is a detection marker co-expressed with the CAR transgene on day 10 post electroporation (gated on living, i.e. 7-AAD negative cells) is shown.

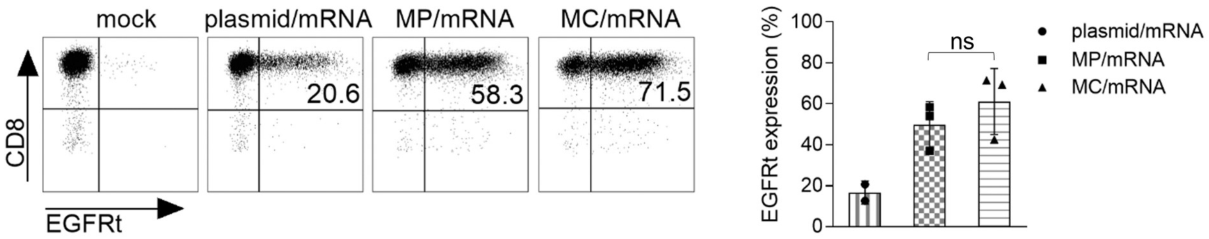


**Supplement Fig. 2. SB transposition efficiency of CD19-CAR from plasmid, MP and MC DNA vectors in combination with SB100X mRNA**

$10^6$ Activated $CD8^+$ T cells were electroporated with 1 µg of plasmid or equimolar amount of MP and MC encoding CD19-CAR along with 4 µg of SB100X mRNA. Efficiency of gene transfer was assessed by EGFRt expression which is a detection marker encoded *in cis* with the CAR transgene. Left: representative flow cytometric analysis of EGFRt expression on day 10 post electroporation (gated on living, i.e. 7-AAD negative cells). Right: EGFRt expression obtained from 2 different donors for plasmid/mRNA and 3 different donors for MP/mRNA and MC/mRNA. Data shown are mean values + SD with $p<0.05$=*, $p<0.005$=**, $p<0.0005$=***, ns= not significant by Student’s t-test.

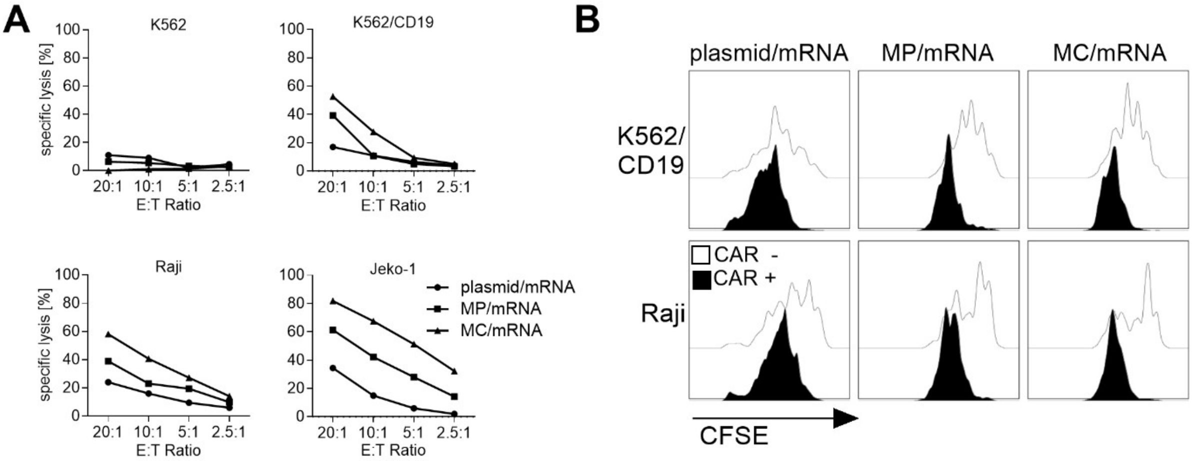


**Supplement Fig. 3. Antitumor functionality of unenriched CD19-CAR T cells generated by SB-mediated transposition from plasmid, MP and MC DNA vectors in combination with SB100X mRNA.**

(**A, B**) $10^6$ activated $CD8^+$ T cells were electroporated with 1 µg of plasmid or equimolar amount of MP and MC encoding CD19-CAR along with 4 µg of SB100X mRNA. Functional assays were performed on day 12 post electroporation with unenriched CD19-CAR T cells. **(A)** Cytotoxic potency of unenriched CD19-CAR T cells. $CD8^+$ CAR T cells that were co-cultured with luciferin and $CD19^+$ target tumor cell lines stably expressing firefly luciferase at different effector to target (E:T) ratios. Cytotoxicity was evaluated after four hours of coculture with a bioluminescence-based assay. Data shown are mean values obtained from 2 different donors. **(B)** Proliferation of unenriched CD19-CAR T cells. A representative flow cytometric histogram of $CD8^+$ T cells proliferation is shown. CFSE labelled T cells were co-cultured with $CD19^+$ target cells (K562/CD19, Raji) for 72 h. Number of proliferation cycles was assessed by CFSE dye dilution. Black and white histograms show proliferation from $CAR^+$ and $CAR^-$ T cells, respectively No exogenous cytokines were added to the assay medium.

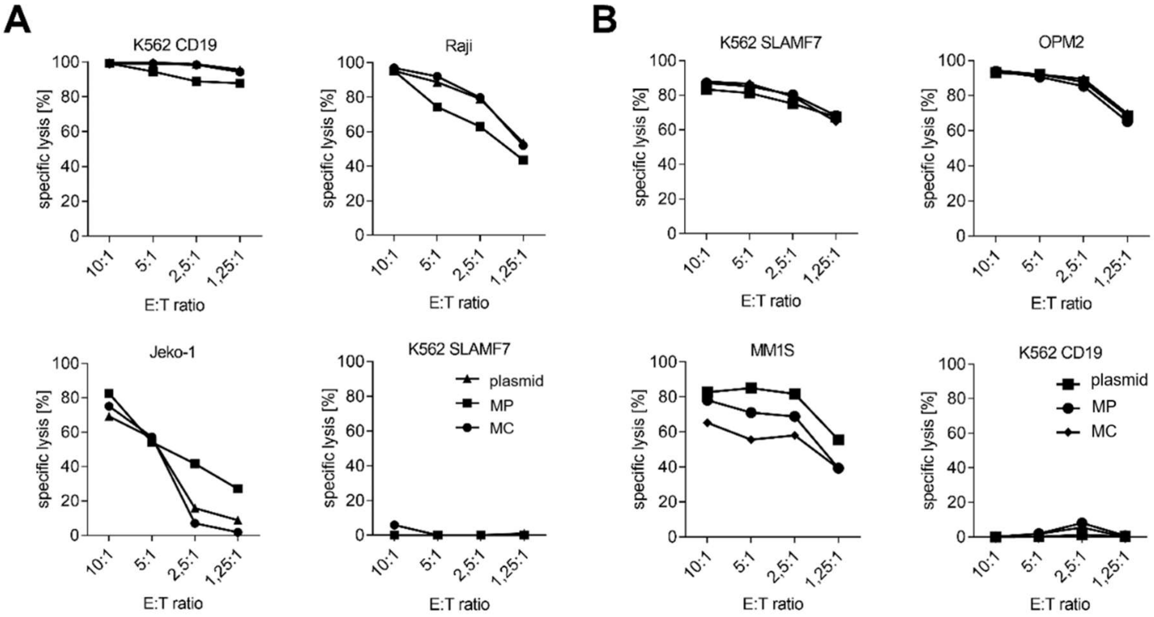


**Supplement Fig. 4. Antitumor potency of $CD8^+$ CD19- and SLAMF7-CAR T cells *in vitro***

**(A)** Cytotoxic potency of $CD8^+$ CD19-CAR T cells. **(B)** Cytotoxic potency of $CD8^+$ SLAMF7-CAR T cells. **(A, B)** $CD8^+$ CAR T cells were co-cultured for 24 hours with target tumor cells stably expressing firefly luciferase and in the presence of luciferin at different effector to target (E:T) ratios. Specific cytotoxicity was evaluated with a bioluminescence-based assay. Data shown are mean values obtained from two different donors.
